# Lipidomics Explorer: membrane lipid profiles of cancerous and non-cancerous human cell models to support drug discovery and modelling

**DOI:** 10.64898/2026.11.27.769600

**Authors:** Aurélie H. Benfield, Grégoire J.-B. Philippe, Reuben S.E. Young, Ferran Nadal-Bufí, Rangika Perera, Luis Pedro Coelho, Stephen J. Blanksby, Sónia Troeira Henriques

## Abstract

Cancer cell membranes are central to tumour progression and therapeutic response, yet how malignant transformation modulates plasma membrane lipid organisation and surface properties across cancer types remains poorly defined. This limits the physiological relevance of membrane models widely used in preclinical drug discovery. Here, we generated a curated lipidomic resource and an online visualisation platform, *Lipidomics Explorer,* comprising cancerous and non-cancerous cell models. We defined both total lipid composition and outer leaflet glycerophospholipid distribution by integrating quantitative shotgun lipidomics and selective phospholipase digestion and also measured their cell surface charge. Whole-cell lipid class (sum) composition was remarkably consistent across melanoma cell lines but substantially heterogeneous across the other cancer models. Cancer cells generally displayed lower sphingomyelin proportion and a more negative surface charge, than their non-cancerous counterparts. The well-characterised glycerophospholipid asymmetry observed in the plasma membrane of red blood cells was not evident in the other cells examined. Instead, glycerophospholipid class and species proportions in the outer plasma membrane leaflet closely resembled those of the intracellular lipid pool. Together, these findings reveal cancer-specific features of plasma membrane organisation and provide a quantitative resource for modelling cancer cell membranes. This resource may improve predictions of membrane biophysical behaviour, drug permeability, selectivity, and delivery, supporting the development of membrane-targeting therapeutics and delivery systems.

**Graphical abstract:** 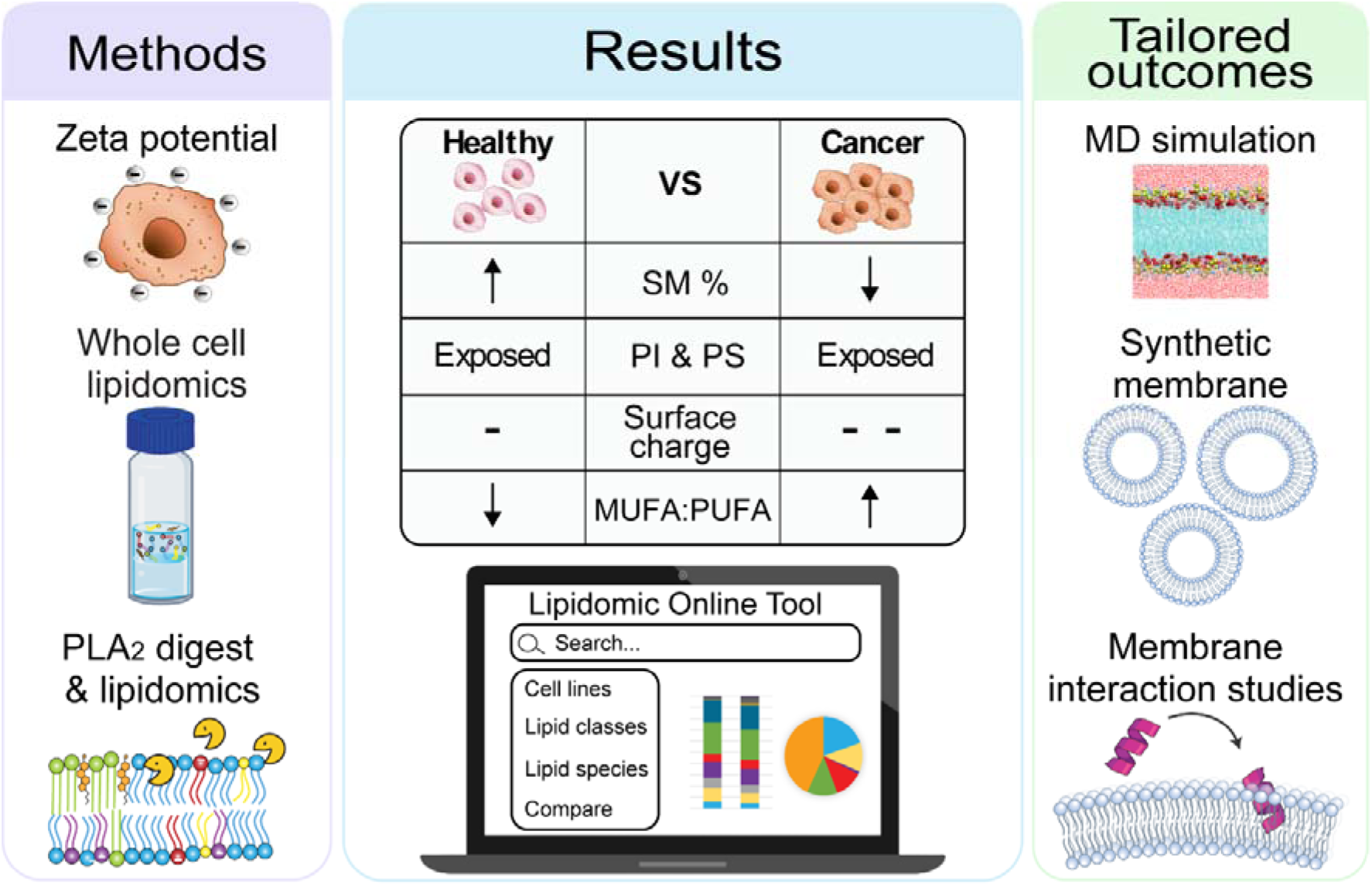

## 1. Introduction

Cancer cell lines are essential models in oncology, underpinning fundamental research and early drug development through their scalability and reproducibility. Genomic, transcriptomic and proteomic profiling of these model cells has revealed disease mechanisms and molecular drivers that reflect patient tumours ^1–3^. However, the metabolome, and in particular the lipidome remains relatively underexplored.

Rather than being passive barriers, cancer cell membranes are dynamic structures and active regulators of malignancy ^4,5^. The cell membrane is mainly composed of lipids, proteins and carbohydrates, with glycerophospholipids assembled as a bilayer with their polar headgroups located on the outside of the membrane and their fatty acyl chains forming the hydrophobic core of the membrane. Beyond their structural role in the lipid bilayer, membrane lipids modulate cellular metabolism and are involved in lipid-mediated signalling. In fact, lipidome reprogramming, including dysregulated cholesterol homeostasis ^6,7^, the externalisation of anionic lipids ^8,9^, and the remodelling of lipid raft organisation ^10^ are all associated with cancer. These alterations modulate membrane fluidity and domain formation and amplify oncogenic signalling pathways, which influence tumour progression and metastatic behaviour, modulate drug selectivity, drug-target binding and membrane permeability, and affect the efficacy of targeted, lipid-based drug-delivery systems ^11,12^.

Despite the recent advances in quantitative lipidomics that enable comprehensive cellular analyses ^13^, resolving membrane lipid composition remains challenging because lipids are unevenly distributed across organelles and membrane bilayer leaflets. It is assumed that in all healthy cells the lipid classes are asymmetrically distributed across the two leaflets, where anionic phospholipids such as those containing phosphatidylserine (PS)-, and phosphatidylinositol (PI)-headgroups, and the conical zwitterionic phospholipids containing phosphatidylethanolamine (PE)-headgroups are sequestered into the inner leaflet ^14,15^. In contrast, cancer cells are often described as exhibiting lipid scrambling, exposing the negatively charged lipids on the outer exoplasmic leaflet ^16,17^. This loss of asymmetry has been suggested to impact membrane biophysics, signalling, and multidrug resistance through altered membrane rigidity and drug permeability ^18–20^.

Here, we comprehensively characterise the plasma membrane lipid composition of a diverse panel of routinely used cell models of melanoma, breast cancer, and leukemia, alongside their healthy counterparts. Using shotgun lipidomics combined with enzymatic digestion of the exoplasmic leaflet, we determine both the total lipid composition and the phospholipid distribution across the outer membrane leaflet. In parallel, we assess cell surface charge via zeta-potential measurements to determine whether there is a correlation between cell surface charge and the abundance of negatively charged phospholipids exposed at the cell surface.

We found that cancer cells contain less sphingomyelin and are generally more negatively charged than their healthy counterparts, with melanoma cells exhibiting the most negative surface potentials. Interestingly, acyl chain length and saturation profiles remain conserved not only across the different cell lines, but also between the exoplasmic leaflet and the intracellular compartments (including the intracellular leaflet). Notably, the macroscopic negative cell surface charge is not consistently associated with the proportion of externalised negatively charged phospholipids. Moreover, the non-cancerous nucleated cells investigated here do not exhibit the pronounced lipid asymmetry characteristic of red blood cell plasma membranes. By defining the lipid composition, surface charge, and transbilayer organisation of these cancer and non-cancerous cell models widely used in drug development, this study provides molecular insight and an online resource to support rational drug design, targeted delivery, and improved predictive validity of *in vitro* and *in silico* preclinical studies.

## 2. Material and Methods

### 2.1. Cell culture

Cells were maintained in tissue culture flasks at 37 °C in a humidified incubator with 5% CO₂ and subcultured at 80-90% confluence by dilution. Unless otherwise stated, culture media were supplemented with heat-inactivated fetal bovine serum (FBS; 56°C, 30 min) and 1% (v/v) penicillin/streptomycin (P/S). HeLa (ATCC CCL-2, RRID: CVCL_0030), HFF-1 (ATCC SCRC-1041, RRID: CVCL_3285), MCF-7 (ATCC HTB-22, RRID: CVCL_0031), MDA-MB-231 (ATCC HTB-26, RRID: CVCL_0062), MDA-MB-468 (ATCC HTB-132, RRID: CVCL_0419), MDA-MB-435S (ATCC HTB-129, RRID: CVCL_0622, and HaCaT (Cytion 300493, ATCC CVCL_0038) cells were cultured in DMEM containing 10% (v/v) FBS and 1% P/S. WM164 (Rockland WM164-01-0001, RRID: CVCL_7928) and HT144 (ATCC HTB-63, RRID: CVCL_0318) cells were cultured in RPMI 1640 supplemented with 5% FBS and 1% P/S, whereas K562 (ATCC CCL-243, RRID: CVCL_0004), and MM96L (Queensland Institute of Medical Research, CVCL_D853) cells were maintained in RPMI 1640 with 10% FBS and 1% P/S; MM96L medium was additionally supplemented with 1 mM sodium pyruvate. HL-60 cells were cultured in RPMI 1640 containing 15% FBS and 1% P/S. MCF10A (ATCC CRL-10317, RRID: CVCL_0598) cells were maintained in DMEM/Ham’s F-12 supplemented with cholera toxin (100 ng/mL), epidermal growth factor (20 ng/mL), insulin (0.01 mg/mL), hydrocortisone (500 ng/mL), 5% Chelex-treated horse serum, and 1% P/S. HEMa (ATCC PCS-200-013) were cultured in media 254 with phorbol myristate acetate-free human melanocyte growth supplement-2 and HEKa (ATCC PCS-200-011) were culture in EpiLife™ medium, with 60 µM calcium and human keratinocyte growth supplement. All cell lines were authenticated by short tandem repeat profiling and routinely tested for mycoplasma contamination.

### 2.2. Primary cell isolation

Fresh human red blood cells (RBC) and peripheral blood mononuclear cells (PBMC) were isolated from three healthy donors under a protocol approved by the Queensland University of Technology Biosafety Committee (Project ID: 5167) and consent was obtained from all participants. RBCs were isolated by centrifuging the blood at 1,500 *g* for 1 min and washed three times with Dulbecco’s phosphate-buffered saline (DPBS; pH 7.0-7.3, 138 mM NaCl, 2.7 mM KCl, 8.1 mM Na_2_HPO_4_, 1.5 mM KH_2_PO_4_) in glass vials. PBMCs were isolated by density gradient centrifugation using Ficoll-Paque PREMIUM (GE healthcare; protocol 28-4039-56 AD)^21^.

### 2.3. Lipid extraction from cell membranes

Whole cell lipid extracts were prepared following a method based on Matyash *et al.* (2008)^22^ and adapted by Young, *et al.* (2021)^23^. Cells were trypsinised and counted using an automated TC-20 cell counter (BioRad). Triplicates of 10^6^ cells were pelleted in microfuge tubes, washed with DPBS twice, and stored at -80 °C before extractions. Fresh stock solvent mix containing 370 µL methyl tert-butyl ether (MTBE) with 0.01% butylated hydroxytoluene (BHT) and 20 µL SPLASH LIPIDOMIX® Mass Spec Standard (Avanti Polar Lipids) was made per 10^6^ cells to enable quantification of lipids on mass spectrometry. Lipid extracts were performed in 2 mL glass vials, where cell pellets were homogenized in 110 µL of methanol followed by the addition of 390 µL of solvent mix and continuous agitation for 1 h. Phase separation was performed by vortexing samples after adding 100 µL ammonium acetate (150 mM) followed by centrifugation for 5 min at 2,000 *g*. The upper organic phase was transferred to a clean 2 mL glass vial and stored at -80 °C before analysis. Lipid extractions were performed in at least nine samples per cell line: three independent biological replicates (i.e., three independent culture flasks), each comprising three technical replicates (i.e., three cell pellets from the same flask).

### 2.4. Digestion of outer leaflet with phospholipase A_2_

Digestion of the outer layer of the cell membrane bilayer with phospholipase A_2_ (PLA_2_) was adapted from Lorent, *et al.* (2020)^14^. Cells were trypsinised and washed in DPBS twice, counted and resuspended to 1.2 x 10^6^ cells/mL in DPBS. Three 250 µL aliquots (3 x 10^5^ cells) in 2 mL glass vials were allocated for each treatment to determine composition of outer membrane leaflet and intracellular lipid pool. Treatment 1: no enzyme to obtain total undigested lipid composition, treatment 2: 2 µL of PLA_2_ (100 µM stock from *Apis mellifera*) for ∼30 min to digest outer cell membrane layer, and treatment 3: 6 freeze/thaw cycles and 5 min sonication to cells, followed by 2 µL of PLA_2_ for ∼30 min to ensure whole cell digestion and viability of enzyme. To confirm that the inner leaflet of the cell plasma membrane was intact and not digested by PLA_2_, aliquots of 10 µL were taken from each condition to investigate the presence of the cytosolic enzyme lactate dehydrogenase (LDH) in the supernatant. Reactions were stopped using 100 µL stop buffer (25 mM HCl in saturated NaCl (36%) solution). Samples from treatment 2 exhibited an increased proportion of lysophospholipids and a corresponding decrease in glycerophospholipids (GP) relative to undigested controls, confirming successful digestion of plasma membrane outer leaflet GPs, while treatment 3 resulted in near-complete digestion of GPs.

### 2.5. Lactate dehydrogenase assay

10 µL of each digest treatments were added in a 96-well black microplate (Perkin Elmer) and diluted with 80 µL DPBS. 30 µL of substrate containing 600 µM NADH and 24 mM pyruvate was added to each well for a final concentration of 150 µM NADH and 6 mM pyruvate. The consumption of NADH was followed over time by measuring the fluorescence emission intensity (λ_exc_ = 340 nm, λ_em_ = 450 nm) for 30 min every 30 s with a CLARIOstar microplate reader. Fluorescence in treatment 1 and 2 should stay relatively high as cell membrane remains intact and the cytoplasmic LDH is not able to process NADH. However, LDH is released from cells which have been sonicated in treatment 3 and therefore is able to process NADH which results in a decrease in fluorescence intensity.

### 2.6. Lipidome analysis via shotgun lipidomics

Lipid extracts were analysed by tandem mass spectrometry using a triple quadrupole instrument (6500 QTRAP, SCIEX, ON, Canada), following a workflow adapted from Young *et al.* (2021) ^23^. Prior to analysis, lipid extracts from 3 x 10^5^ or 10^6^ cells were diluted 1:33 or 1:100 in LC-MS-grade methanol (LiChrosolv®), repectively. Diluted samples were combined with a continuous infusion of 5 mM ammonium acetate in methanol via a 100 µL injection loop and introduced directly into the electrospray ionisation source at a flow rate of 15 µL/min.

Class-specific lipid species were detected using precursor ion and neutral loss scanning modes. Phosphatidylcholine (PC) and sphingomyelin (SM) were identified by precursor ion scanning at *m/z* 184.2 (collision voltage (CV) 39 V). Phosphatidylethanolamine (PE), phosphatidylserine (PS), phosphatidylinositol (PI), phophatidylglycerol (PG) were detected using neutral loss scans at *m/z* 141.1 (CV 29 V), *m/z* 185.2 (CV 29 V), *m/z* 277 (CV 32 V), and *m/z* 189.1 (CV 29 V), respectively. Instrument conditions were maintained with a transfer capillary temperature of 150 °C, curtain gas set to 20 arbitrary units, and collision gas (CAD) set to 10 arbitrary units. Declustering, entrance, and exit potentials were set to 50 V, 11 V, and 16 V, respectively.

Raw data files generated on the 6500 QTRAP platform were processed using LipidView® software (version 1.3 beta; SCIEX). Lipid species were annotated and quantified relative to class-specific deuterated internal standards, with isotope correction applied to account for natural isotopic abundance. Data for odd-chain and ether lipids were obtained but were not included in our study as the assignment of isobaric species could not be performed with sufficient confidence using low-resolution mass spectrometry. Data visualisation and statistical analyses were performed using Microsoft Excel.

### 2.7. Cholesterol quantification by derivatization method

A method adapted from Liebisch, *et al.* (2006) ^24^ was used to quantify cholesterol (Chol) from cell lipid extracts. Briefly, cell lipid extracts (50 µL) were dried under nitrogen gas before adding 500 µL of chloroform and 100 µL of acetyl chloride to convert free Chol to cholesteryl acetate (CE 2:0). Samples were mixed, incubated at room temperature for 1 h and dried under N_2_. Dried lipid samples were redissolved in 1 mL methanolic NH_4_OAc (10 mM) and stored at -20 °C. 50 µL samples were loop injected in the electrospray ionization source of the mass spectrometer (6500 QTRAP, SCIEX, ON, Canada) using a flow of methanolic NH_4_OAc (5 mM). Quantification was performed by combining reaction monitoring transitions of m/z 446.4 > 369.4 (CE 2:0) for Chol and *m/z* 453.4 > 376.4 (D_7_-CE 2:0) for the deuterated D_7_-Chol internal standard. Mean cholesterol content was calculated from three independent biological replicates, with each biological replicate comprising three technical replicates.

### 2.8. Zeta (ζ) potential measurement

Cells grown to 80% confluency were harvested using either the Gibco® cell dissociation buffer or 0.25% Trypsin-EDTA if cells did not detach with the dissociation buffer. Cells were then centrifuged and resuspended in cold DPBS at 2.5 x 10^5^ cells/mL and stored on ice until measurement. Disposable zeta cuvettes (Malvern, Folded capillary zeta cell) were rinsed with 100% ethanol, then ddH_2_O followed by DPBS. Cuvettes were filled with cell suspension and placed in the zetasizer (Malvern, Zetasizer Nano ZS) and equilibrated for 500 s at 37 °C. Twelve measurements were acquired at 40 V with 50 sub-runs and 90 s pause between each run. The experiments were conducted in three biological replicates using cell suspensions obtained from independent cell passages.

### 2.9. Data and statistical analysis

Lipid species identified by LipidView were grouped by lipid class (PC, PE, PI, SM, PG and Chol) and molecular species (e.g., a PC with 34 carbons and 1 double bond PC 34:1). Lipid abundances were quantified relative to internal standards and expressed as the mean percentage contribution of each lipid species or classes to the total lipid abundance within each sample. At least three different passages or biological replicates containing three technical replicates were used to obtain data for each cell line. One-way analysis of variance (ANOVA) with Tukey’s multiple comparison test was used to determine statistical significance for the ratio of monounsaturated versus polyunsaturated fatty acid and for ζ-potential of cells. To compare the proportion of lipid classes and the fatty acid species between cell lines, 2-way ANOVA was performed. Results were considered statistically significant when p-value ≤ 0.05.

## 3. Results

To establish a lipidomic baseline, we characterised a diverse panel of human cancer cell lines commonly used as *in vitro* models and compared them with relevant non-cancerous cells. The panel included four BRAF^V600E^-mutant melanoma cell lines with distinct genetic and phenotypic traits and with unique applications in research: MM96L (highly adaptable to investigate phenotype switching), WM164 (derived from stage IV melanoma, retaining wild-type p53), HT144 (mutant p53, highly-sensitive to radiation), and MDA-MB-435S (highly aggressive and amelanotic, commonly used to investigate late-stage metastasis and cell invasion). These were compared with immortalised skin cells, including HFF-1 fibroblasts and HaCaT keratinocytes, and primary human epidermal melanocytes (HEMa) and keratinocytes (HEKa) as healthy controls. The breast cancer panel included the triple-negative cell lines MDA-MB-231 and MDA-MB-468, and the hormone receptor-positive MCF-7, with MCF10A cells as the typical non-cancerous breast epithelial model. The leukaemia panel included K562 (erythroleukemic line, used as a model of chronic myeloid leukemia) and HL-60 cells (acute myeloid leukemia model). These were compared with healthy primary peripheral blood mononuclear cells (PBMC) and red blood cells (RBC), which are widely used in toxicity assays and are the most well-characterised cells regarding their cell membrane lipid composition. Finally, we included HeLa cells, a cervical cancer model, and a widely used model in cell biology, tumour biology, and drug delivery research.

To maximize accessibility and utility of the dataset, we created *Lipidomics Explorer*, an interactive online platform to visualise and compare lipidomic profiles across all cell lines included in this study. *Lipidomics Explorer* is available at https://benfield2026-lipidomics.netlify.app/#classes.

### 3.1. Whole-cell lipid profiling reveals reduced proportion of sphingomyelin in cancerous cells compared to healthy counterparts

Biological membrane lipid composition varies among cell types, organelles and between the two leaflets of a lipid bilayer. In mammalian cells, this complexity is largely determined by three major classes of structural lipids: glycerophospholipids (GP), sphingolipids and sterols (Fig.1a). GPs are the most abundant lipids and include phosphatidylcholine (PC), phosphatidylethanolamine (PE), phosphatidylserine (PS), phosphatidylinositol (PI), phosphatidylglycerol (PG), each distinguished by its polar headgroup and with varying fatty acyl chain composition. Sphingomyelin (SM) and cholesterol (Chol) are additional structural lipids that contribute to the formation of membrane domains, known as lipid rafts ^25,26^. Given the central role of these lipid classes in membrane organisation and function, we first quantified their abundance and determined their relative molar proportion in whole-cell extracts (Fig. 1b, workflow 1).

**Figure 1:**
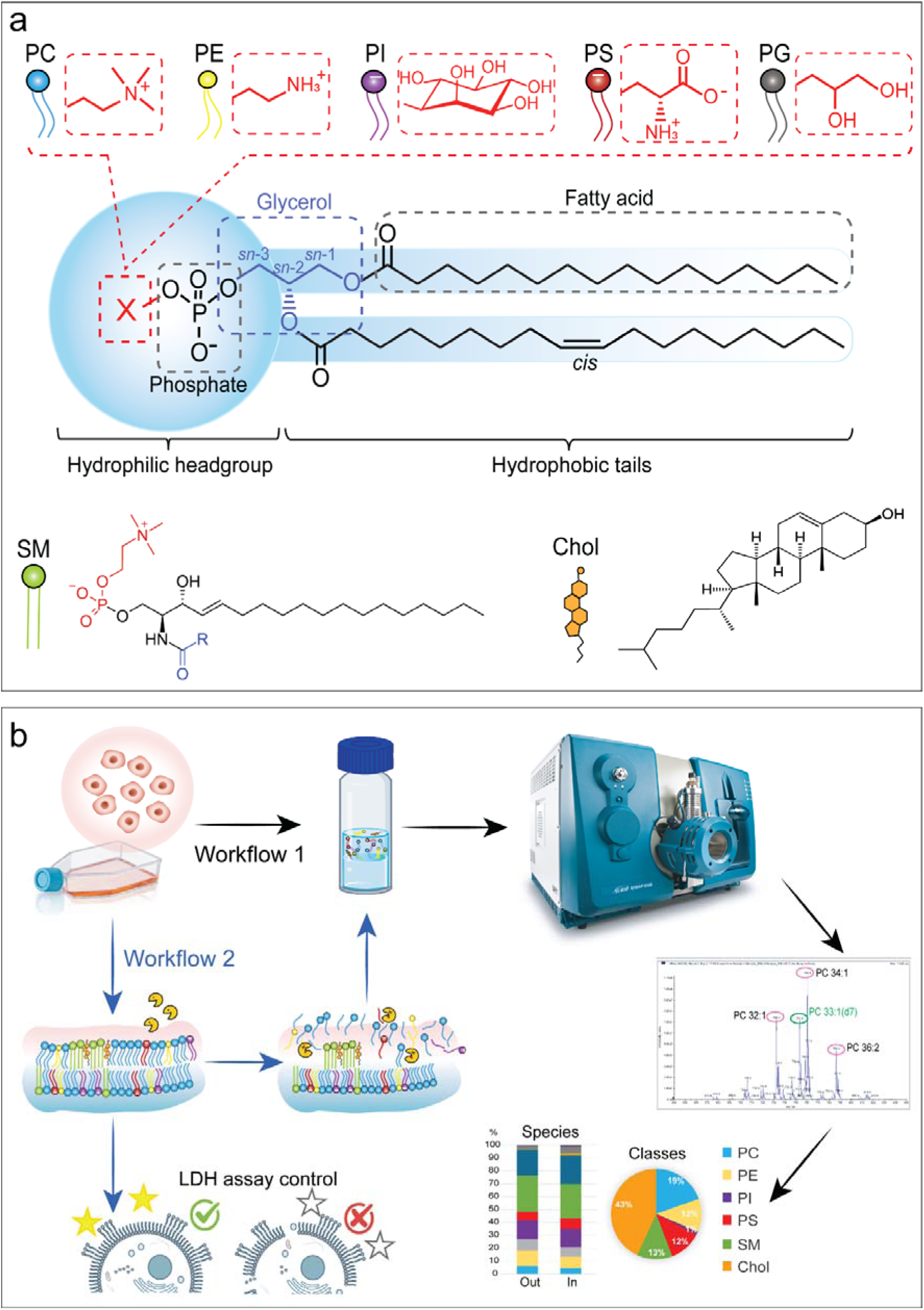
Lipid species identified using two complementary shotgun lipidomics approaches. a. Schematic representation with chemical structure of a glycerophospholipid (GP) composed of a hydrophilic head group and two hydrophobic tails made of two fatty acyl (FA) chains that can vary in the number of carbons and double bond (example here being 16:0/18:1 (9*Z*)). Major GP polar headgroups have a phosphate group linked to (red x) choline (PC), ethanolamine (PE), inositol (PI), serine (PS) or glycerol (PG). Chemical structure of sphingomyelin (SM), with R in blue representing a fatty acyl chain, and cholesterol (Chol) are also shown. b. Illustration of the experimental lipidomics workflows used in this study. In workflow 1: lipids are extracted from whole cells following trypsinisation and solvent-based extraction. Lipid extracts are analysed by mass spectrometry, and abundance of individual lipid species quantified relative to internal standards. In workflow 2: intact cells are treated with phospholipase A₂ (PLA₂), which selectively hydrolyses GPs at the *sn*-2 position (see panel a), generating a free fatty acid and a lysophospholipid. Following digestion (∼30 min), PLA₂ is inactivated, and lipids are extracted and analysed by mass spectrometry. Membrane integrity during PLA₂ treatment is monitored using a lactate dehydrogenase (LDH) release assay to ensure that digestion is mostly restricted to GPs in the outer leaflet.

Despite the well-established heterogeneity and phenotypic plasticity of melanoma cells^27,28^, the proportion of the different lipid classes in melanoma cells was remarkably similar across all studied cell lines, and distinct from non-melanoma cell lines. These cells had very similar lipidomic profile composed of 38-41% PC, 28-31% Chol, 11-15% PE, 7-10% PI, 5-7% PS, 2-4% SM (Fig. 2). The main difference between melanoma cells and their healthy counterparts was the higher Chol proportion found in both immortalised keratinocytes (43% in HaCaT) and primary melanocytes (35% in HEMa), the latter serving as the direct healthy control for melanoma. Notably, an inverse trend is observed for PC, which decreases significantly in both HaCaT and HeMa compared to melanoma cells. HEKa, the healthy keratinocytes, contained significantly less Chol (24%) than both healthy and most melanoma cells (see File S1 for *p*-value). In addition, a slightly higher proportion of sphingomyelin (SM) (6-8%) was observed in healthy cells compared with the cancerous cells (2-4%); however, this difference was not always statistically significant (File S1).

**Figure 2:**
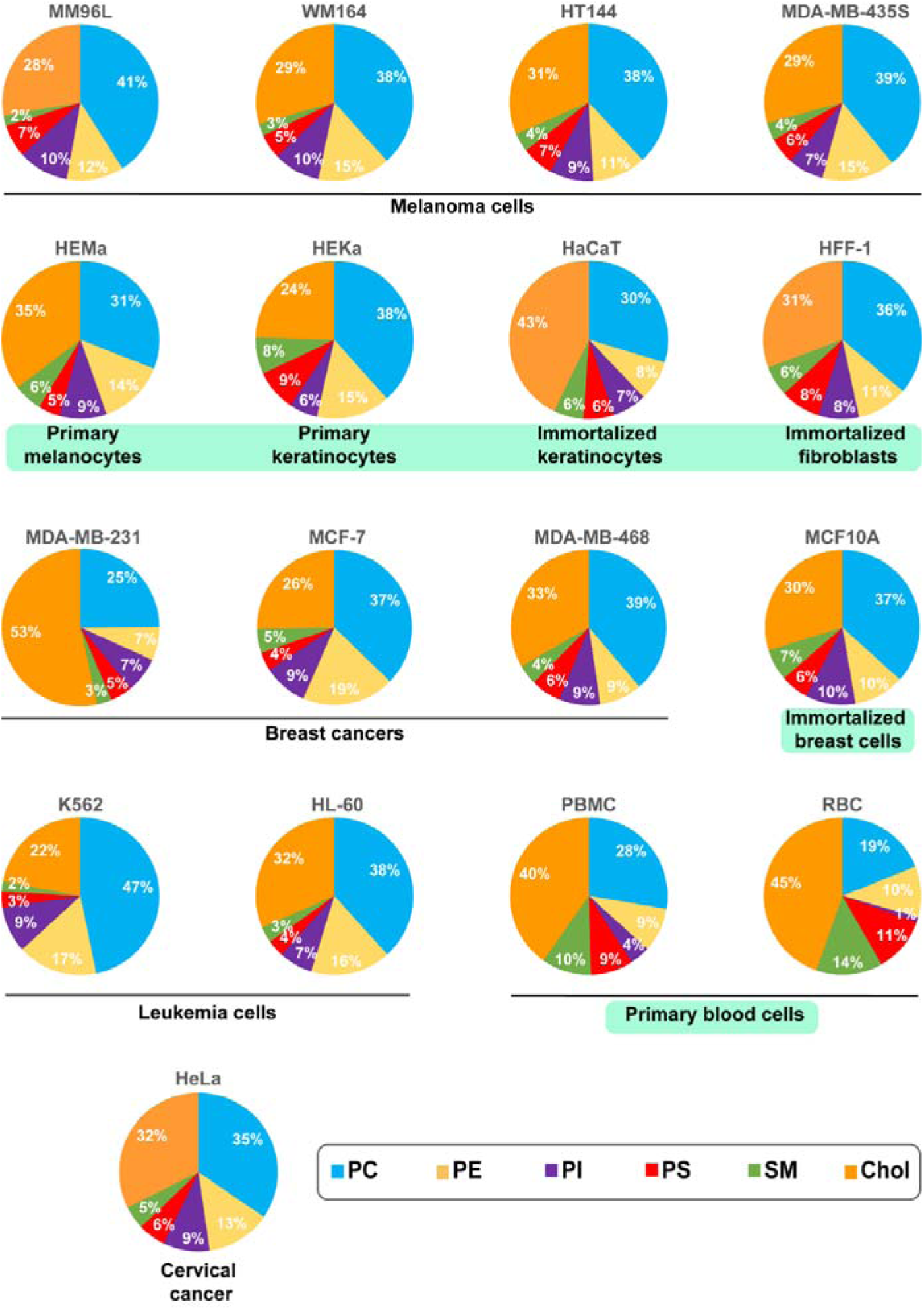
Total lipid composition of a panel of cancerous and non-cancerous cells. Pie charts represent the relative molar abundance of major membrane lipids, including phosphatidylcholine (PC), phosphatidylethanolamine (PE), phosphatidylinositol (PI), phosphatidylserine (PS), sphingomyelin (SM) and cholesterol (Chol). Phosphatidylglycerol (PG) was found to be consistently ≤1% and thus is not included in these charts (see later). Green panel indicates healthy cells including primary cells and immortalised healthy cell lines (i.e. HaCaT, HFF-1, MCF10A). Lipids within each class were quantified by shotgun lipidomics using a triple-quadrupole mass spectrometry platform (see Fig. 1b, workflow 1). See also Files S1 for statistical analyses.

Unlike melanoma cells, the whole-cell lipidome profiles of breast cancer cell lines exhibited high inter-cell line variation. Notably, MDA-MB-231 had the highest level of Chol (53%, *p* < 0.0001), not only among the breast cancer models but across all the cell lines analysed. MDA-MB-468, the other triple negative breast cancer analysed, had 33% Chol, whereas MCF-7 cells had the highest proportion of PE (19%, *p* < 0.0001) compared to the other two breast cancer cells. Additionally, the proportion of SM in the non-cancerous MCF10A control cells (7%) was higher than in the breast cancer cells (≤ 5%) (see *p*-values in File S1).

Total lipid composition of leukemia cell models differed the most when comparing them to healthy counterparts, RBCs and PBMCs. Given their closer lineage and functional similarities, PBMCs, a heterogeneous population of immune cells including T and B lymphocytes, natural killer cells, and monocytes, represent a more appropriate healthy control for leukemia cells than RBCs. Compared to healthy PBMCs, the leukemia cell lines were characterised by lower proportion of Chol (22-32% vs. 40%, *p* < 0.0001) SM (2-3% vs. 10%, *p* < 0.005) and PS (3-4% vs. 9%, *p* ≤ 0.05), and higher proportion of PC (38-47% vs. 28%, *p* < 0.0001). Furthermore, although K562 is an erythroleukemic cell line that retains erythroid traits, its lipid composition is distinct from that of RBCs; specifically, K562 cells have substantially lower percentage of Chol (22% vs. 45%, *p* < 0.0001), SM (2% vs. 14%, *p* < 0.0001) and of PS (3% vs. 11%, *p* < 0.001), which are counterbalanced by high proportion of PC (47% vs. 19%, *p* < 0.0001) and of PI (9% vs. 1%, *p* < 0.001) (See File S1 for *p*-values).

Distinct differences were evident between the lipidomic profiles of cancerous cells and their respective healthy counterparts. Across the cell lines analysed, healthy cells consistently exhibited a greater fraction of SM compared with cancer cells. Interestingly, despite the significant variability across the 10 cancer cell lines analysed here, the proportion of the major lipid classes in HeLa cells closely match the overall average.

### 3.2. Characterisation of lipid class composition within cancer cells

To investigate molecular profile within lipid classes between healthy and cancerous cells, we analysed the combined fatty acyl composition of lipids; identifying both the level of unsaturation (number of carbon-carbon double bonds) and total carbon number. Within each lipid class, species were identified and quantified at the sum-composition level (i.e. the total number of carbon atoms and double bonds across its two fatty acyl (FA) chains) as the methodology used does not distinguish between FA chain compositional isomers, or double-bond position(s). For instance, PC 34:1 denotes phosphatidylcholine species in which the acyl chains have a total number of 34 carbons and one double bond, the most common corresponding to *sn*-isomer combinations of palmitic acid (FA 16:0) and oleic acid (FA 18:1; e.g., PC 16:0/18:1 or PC 18:1/16:0), but other FA combinations are also possible.

Overall, the lipid sum composition of the examined cancer cells was largely comparable to that of their healthy counterparts (Fig. 3a). Across all cell types, approximately 10-11 molecular compositions were detected within each GP class. Despite this diversity, only a limited number of compositions contributed substantially to the abundance of each class, with PC 32:1, PC 34:1, PE 36:2, and PS 36:1 among the dominant species. However, differences in specific lipid species abundance were observed depending on tissue origin (skin, breast or blood) and cell type (primary versus immortalised) (see File S2 for statistical differences and File S3 for detailed sum composition).

**Figure 3:**
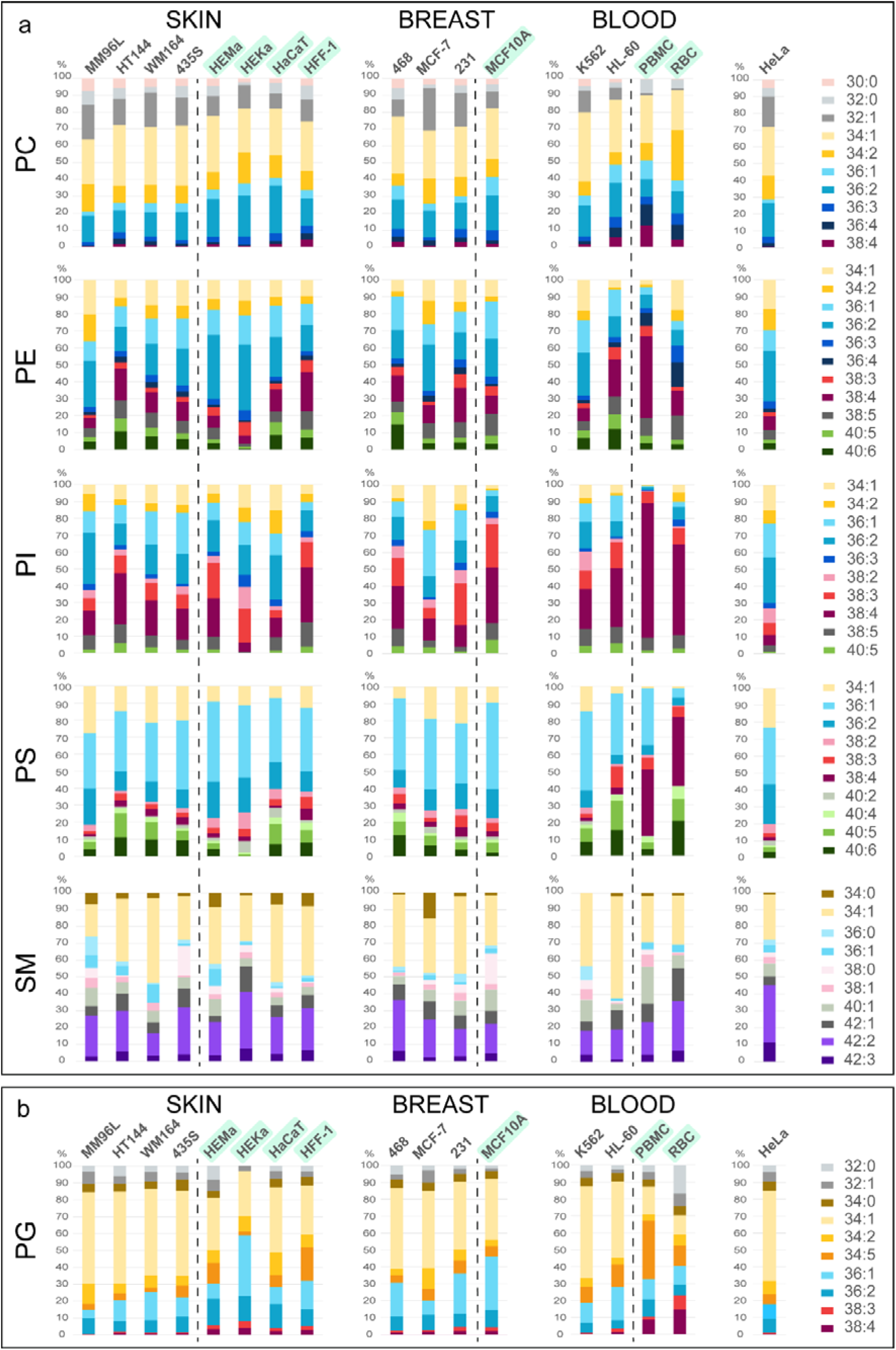
Comparison of the most abundant glycerophospholipid sum compositions in each class across skin, breast and blood derived cancerous and healthy cells. a. Histograms represent normalised abundance of each lipid species at the sum composition level in each of the major classes found in plasma membrane (i.e. phosphatidylcholine (PC), phosphatidylethanolamine (PE), phosphatidylinositol (PI), phosphatidylserine (PS), and sphingomyelin (SM)). Data represent the mean proportion of three biological replicates (i.e. cells obtained from three different cell passages each with three technical replicates). Non-cancerous cells were highlighted in teal and 435S, 468 and 231 were used for MDA-MB-435S, MDA-MB-468, MDA-MB-231, respectively. See file S2 for statistical analyses and file S3 for detailed sum composition. b. Histograms of phosphatidylglycerol (PG) species which are mostly found in mitochondria. See file S2 for statistical analyses and file S3 for detailed sum composition.

In skin-derived cells, melanoma lines exhibited similar overall lipid class distributions (Fig. 2), despite marked differences in lipid sum-composition profiles (Fig. 3a). This variability was less pronounced for PC species, whose compositions were largely conserved across melanoma cell lines, with the exception of MM96L. Among the four melanoma lines, MM96L contained a higher proportion of GPs with shorter fatty acyl chains, whereas HT144 was enriched in longer-chain species. Healthy skin cells also varied in sum composition; however, differences appeared to depend on whether the cells were primary (HEMa, HEKa) or immortalised (HaCaT, HFF-1), without a consistent pattern across groups. No significant trend could be observed for non-cancerous breast cell control (MCF10A) compared to breast cancer cells. Interestingly, PBMCs are characterised by higher carbon numbers in PS, PI, PE classes with a greater proportion of PE 38:4, PI 38:4 and PS 38:4 compared to the leukemia cell lines K562 and HL-60. Although not investigated here, growth conditions and culture-media composition may also influence fatty acyl chain composition. Notably, RBC and PBMCs were the only cells analysed directly after tissue isolation rather than following *in vitro* culture. As a structurally simple cell type lacking a nucleus and intracellular organelles, RBCs have been extensively studied, and our findings are consistent with previous reports^14^.

A noticeable difference between cancerous and healthy cells was observed in phosphatidylglycerols (PG) (Fig. 3b). Although PG species are not a major component of the plasma membrane, they are primarily localised in mitochondria which play an important role in cancer biology ^29^. We found that PG 34:1 accounted for approximately 50% of total PG in cancer cells, compared with around 25% in non-cancerous cells (statistical significance *p* < 0.0001), which instead exhibited a higher proportion of longer polyunsaturated GPs.

It has been reported that, compared to their healthy counterparts, cancer cells have less polyunsaturated GPs and increased monounsaturated GPs to increase the stability of lipid raft domains and their ability to resist ferroptosis ^4,30,31^. Nevertheless, cancer cells can also increase their level of unsaturated phospholipids when they are highly metastatic or in a cancer stem cell state ^32,33^. We found that the proportion of monounsaturated GPs were dominant in cancer cells compared to a more significant fraction of higher-carbon number, polyunsaturated GPs within their healthy counterparts (see Fig. 4a and b).

**Figure 4:**
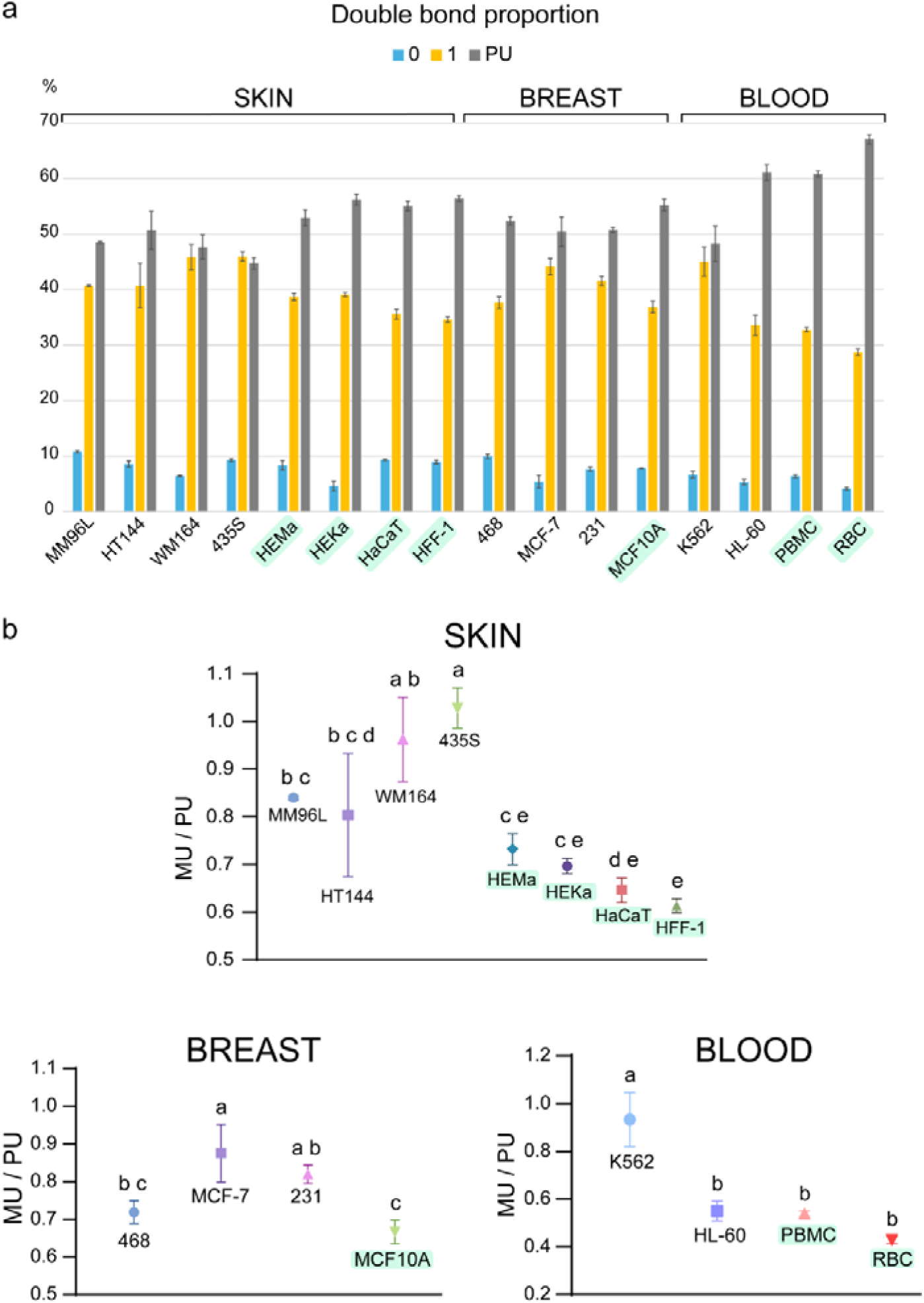
Fatty acyl unsaturation profiles of phospholipids in cancer and non-cancerous cell lines. a. Normalised proportions of saturated (0 double bonds), monounsaturated (1 double bond), and polyunsaturated (≥ 2 double bonds) GPs in cancerous and non-cancerous counterparts (teal) from skin, blood, and breast origins. Data presented as mean ± SD. b. Ratios of monounsaturated to polyunsaturated GPs (MU:PU) in cancerous and corresponding non-cancerous cell lines from skin, blood, and breast tissues. Mean lipid proportion ratio from three biological replicates, presented as mean ± SD. Mean ratio of cells with the same letter (a,b,c,d,e) are not statistically different from each other.

### 3.3. The surface of cancer cells is more negatively charged compared to their healthy counterparts

Electrostatic interactions between therapeutic agents and cell membrane are critical determinants of cellular uptake and pharmacodynamic activity. The surface charge of cancer cells has been suggested to be more negatively charged relative to normal cells ^34,35^; however, measurements to date remain limited. We measured the zeta (ζ)-potential of cells to determine the cell surface charge of a panel of cancer cell lines and where available, their healthy counterparts.

Overall, cancer cells generally exhibited a more negative ζ-potential than their healthy controls (Table 1). Among the tested cell types, melanoma cells displayed the most pronounced negative surface, with ζ-potential values ranging from -20.2 to - 18.3 mV, compared to -18.0 to -12.3 mV observed in healthy skin cell counterparts. The surface charge of breast cancer cells had a broader distribution of ζ-potential values (-13.0 to -17.4 mV); yet are more negatively charged than the healthy immortalised breast cell line MCF10A (-10.9 mV).

**Table 1:** Surface charge of cancerous and non-cancerous cell lines measured via zeta (ζ)-potential^a^.

| **Organ/Tissue** |  | **Cells** | **Mean ζ (mV ± SD)<sup>b</sup>** | **Relative PS & PI on outer leaflet (%)<sup>c</sup>** |
|---|---|---|---|---|
| Skin | Melanoma | WM164 | -20.2 ± 2.4 | 30 |
|  |  | MM96L | -20.2 ± 0.7 | 32 |
|  |  | HT144 | -19.3 ± 0.7 | 32 |
|  |  | MDA-MB-435S | -18.3 ± 1.1 | 29 |
|  | **Non-cancerous** | **HEMa** | -18.0 ± 0.04 |  |
|  |  | **HFF-1** | -17.0 ± 1.0 | 26 |
|  |  | **HaCaT \*\*\*** | -12.3 ± 0.2 | 23 |
| Breast | TNBC | MDA-MB-231 | -17.4 ± 0.9 | 24 |
|  | ER+ | MCF-7 | -15.6 ± 1.3 | 15 |
|  | TNBC | MDA-MB-468<sup>ns</sup> | -13.0 ± 0.6 | 25 |
|  | **Non-cancerous** | **MCF10A\*\*\*<sup>,ns</sup>** | -10.9 ± 0.2 | 26 |
| Blood | Leukemia | K562 | -16.0 ± 1.5 |  |
|  |  | HL-60 | -12.5 ± 0.5 |  |
| Cervix | Cervical cancer | HeLa | -18.6± 1.6 | 20 |

<sup>a</sup> Cells were resuspended at a density of 250,000 cells per sample in DPBS and analysed using a zetasizer.
<sup>b</sup> Mean ζ-potential (mV) from three biological replicate samples derived from independent cell passages, presented as mean ± SD.
<sup>c</sup> Relative combined proportion of phosphatidylserine (PS) and phosphatidylinositol (PI) in the outer leaflet of the plasma membrane, calculated from lipidomics data following PLA<sub>2</sub> digestion (see Fig. 6,7 and *Lipidomics Explorer*).
\*\*\* indicate healthy counterparts that are statistically different from the cancerous cell lines within their organ/tissue origin (*p* **≤** 0.0002). MCF10A are significantly different from MDA-MB-231 (*p* < 0.0001) and MCF-7(*p* = 0.0005) but not MDA-MB-468 (ns).
TBNC: Triple negative breast cancer, ER+: Estrogen receptor positive.

The enhanced negative surface charge of cancer cells has been partly attributed to the externalisation of anionic phospholipids, including PS and PI, which are assumed to be confined to the inner leaflet of the plasma membrane in healthy cells ^14,36^. To investigate the contribution of these lipids to the cell surface charge, we performed selective enzymatic digestion of the outer membrane leaflet followed by quantitative analysis using shotgun lipidomics, as described in the subsequent section.

### 3.4. Outer leaflet phospholipid composition mirrors intracellular phospholipid species distribution

To determine the GP composition of the cell surface, we treated intact cells with PLA_2_ enzyme to selectively digest the phospholipids in the outer leaflet of the cell (Fig. 1b, see workflow 2). Outer-leaflet GPs were identified by subtracting the lipid profiles of PLA_2_-treated cells from those of untreated whole-cell extracts ^14,37^.

Across most cell types, GP class distribution was similar between the cell surface outer leaflet and the remaining intracellular lipid pool, which includes the inner plasma membrane leaflet and intracellular organelle membranes. The major exception was RBC, which showed a pronounced transbilayer asymmetry (Fig. 5a,b). PC was enriched in the outer-leaflet, with 75% of outer-leaflet GPs compared with 37% of the inner leaflet, whereas PE, PS and PI were enriched in the inner leaflet. The findings are consistent with the asymmetry previously reported by Lorent *et al.*^14^

**Figure 5:**
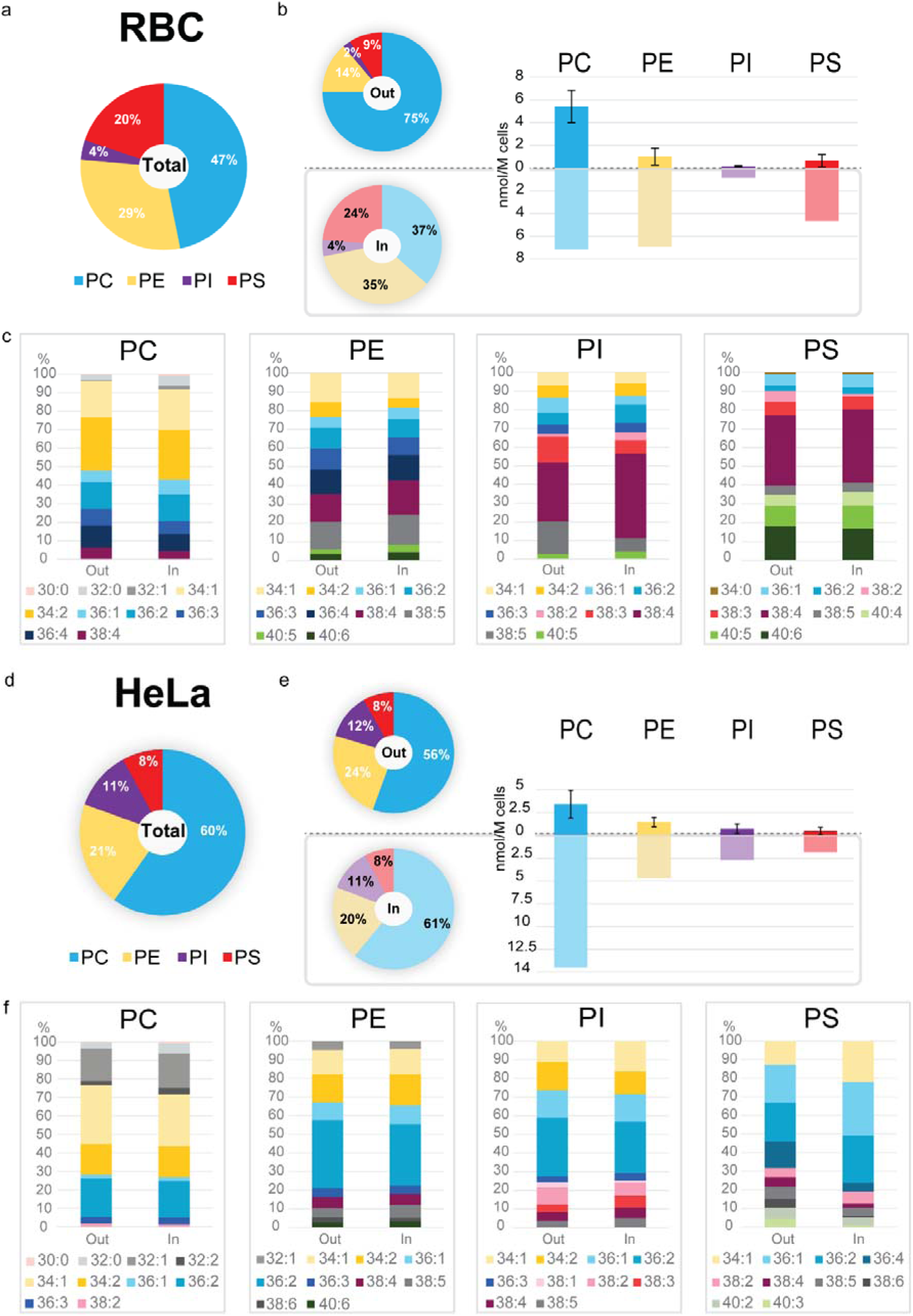
Glycerophospholipid profiles of the outer and inner leaflet of red blood cells and HeLa cells. a & d. Pie charts represent whole cell (Total) glycerophospholipids (GP; phosphatidylcholine (PC), phosphatidylethanolamine (PE), phosphatidylinositol (PI), phosphatidylserine (PS) proportion in red blood cells (RBCs) and HeLa cells. b & e. Pie charts represent the GP proportion in the outer plasma membrane leaflet (Out) and inner leaflet/content (In). Bar graph shows mean GP exposed on the outer plasma membrane leaflet (top of bar graph) and inner leaflet/content (bottom of bar graph) in nmol per million cells (n = 3 biological replicates ± SD) of RBC and HeLa cells. c & f. Normalised proportion of top 10 lipid species in PC, PE, PI and PS classes found on the outer leaflet and inner leaflet of RBC and HeLa cells. See *Lipidomics Explorer* for all species.

Examination of the distribution of individual GP compositions showed that in RBCs, the overall GP species profile was largely conserved between the outer and inner leaflets; the 12 most abundant outer-leaflet species were also the most abundant species in the inner leaflet within each class (Fig. 5c). A greater diversity is more apparent when the less abundant species are also considered (see *Lipidomics Explorer*).

The striking bilayer asymmetry detected in the cell membrane of the RBC was not observed in the other cells investigated. The GP distribution in HeLa cells, one of the most widely used models in cell biology, showed no significant difference in the GP overall proportions of the outer leaflet and the intracellular lipid pool (Fig. 5d-e). There was also no significant difference in the most common individual lipid species found on the outer leaflet or the intracellular space (Fig. 5f).

Small variations between the outer leaflet and the intracellular lipid pool were noticeable in the skin and the breast cell lines without any correlations between cancerous or non-cancerous cells, as exemplified here with HaCaT and MM96L for skin (Fig. 6) and with MCF10A and MDA-MB-231 for breast (Fig. 7; for the other cell lines see *Lipidomics Explorer*). Similarly, no consistent asymmetry within the sum composition profiles of each class was detected between the outer leaflet and intracellular lipid pool in either cancerous or healthy cells. Some variations were observed for PS species, most likely reflecting the relatively low abundance of PS in the cell membrane, with the most pronounced differences observed in HaCaT and MDA-MB-231 (see Fig. 6c and Fig. 7f).

**Figure 6:**
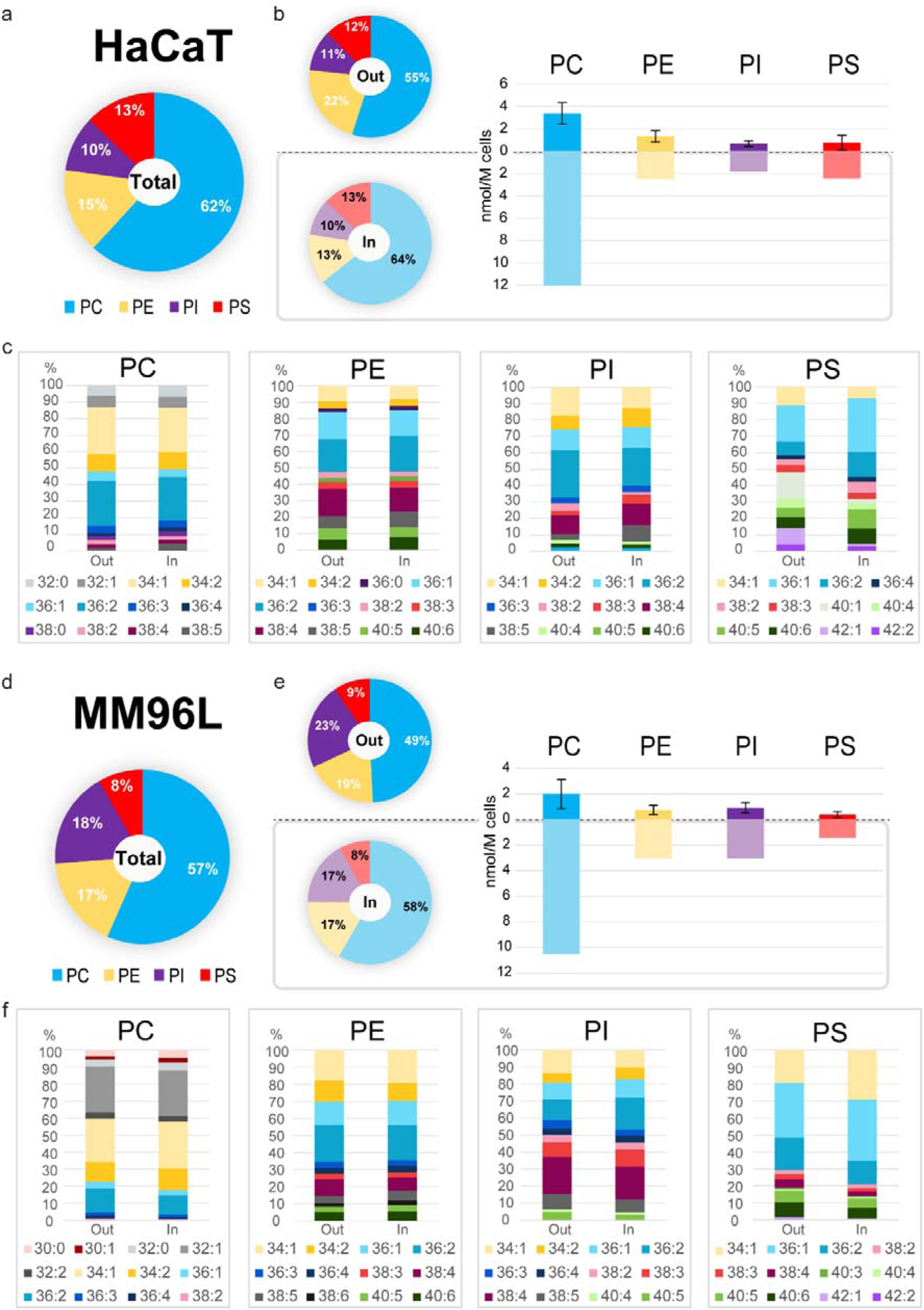
Glycerophospholipid profiles of the outer and inner leaflet of immortalised non-cancerous skin cells and melanoma cells. a & d. Pie charts represent whole cell (Total) glycerophospholipid (GP; phosphatidylcholine (PC), phosphatidylethanolamine (PE), phosphatidylinositol (PI), phosphatidylserine (PS)) proportion in immortalised keratinocytes (HaCaT) and melanoma cells (MM96L). b & e. Pie charts represent the GP proportion in the outer leaflet (Out) and intracellular content including the inner leaflet (In) of the plasma membrane of HaCaT and MM96L. Bar graph shows mean GP exposed on the outer leaflet (top of bar graph) and intracellular content (bottom of bar graph) in nmol per million cells (n = 3 biological replicates ± SD). c & f. Normalised proportion of top 12 lipid species in PC, PE, PI and PS classes found in the outer leaflet and intracellular content of HaCaT and MM96L. See all detected lipid species in *Lipidomics Explorer*.

**Figure 7:**
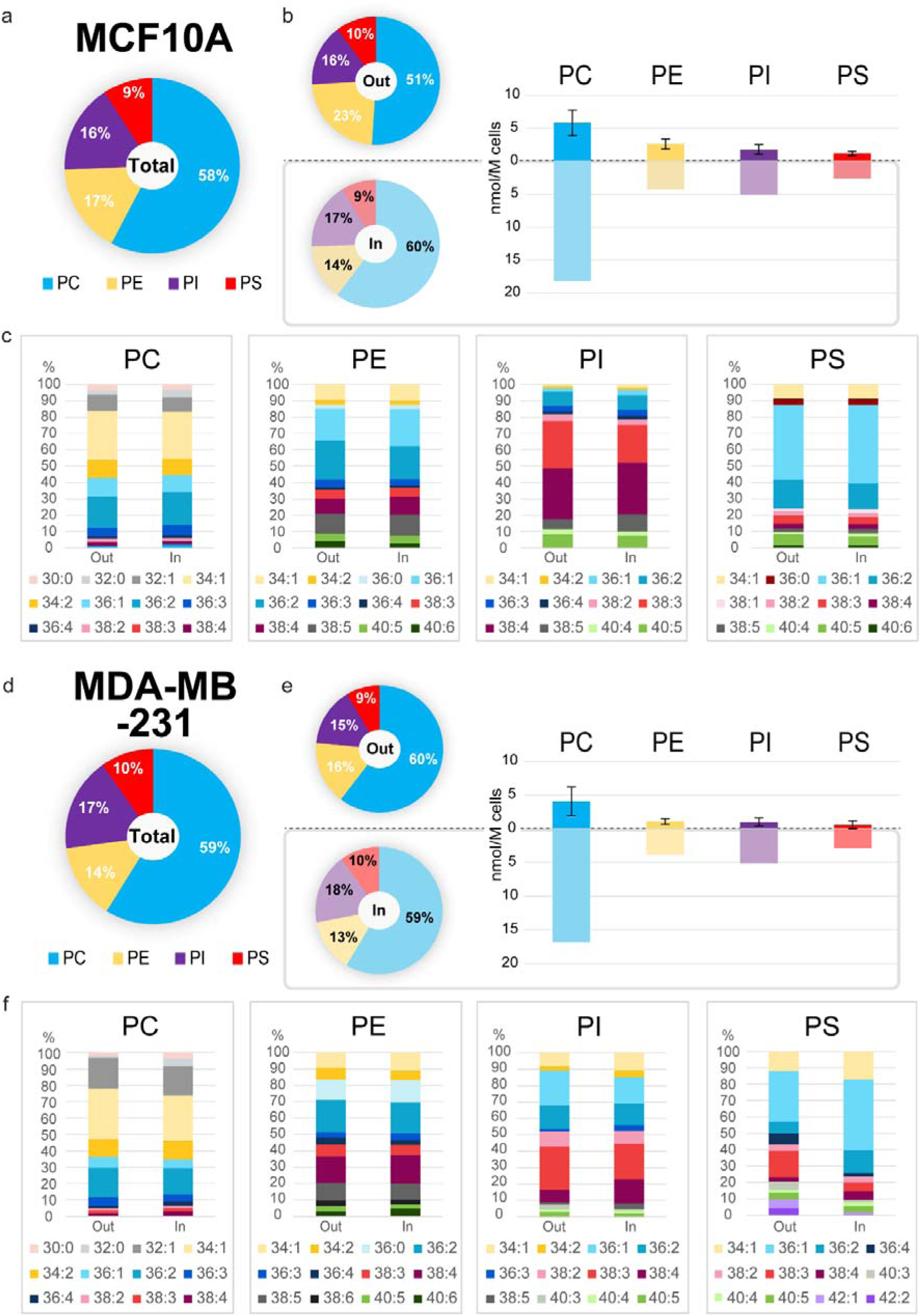
Glycerophospholipid profiles of the outer and inner leaflet of immortalised non-cancerous and cancerous breast cells. a & d. Pie charts represent whole cell (Total) glycerophospholipid (GP; phosphatidylcholine (PC), phosphatidylethanolamine (PE), phosphatidylinositol (PI), phosphatidylserine (PS)) proportion in non-cancerous (MCF10A) and cancerous breast cells (MDA-MB-231). b & e. Pie charts represent the GP proportion in the outer leaflet (Out) and intracellular content including the inner leaflet (In) of the plasma membrane of MCF10A and MDA-MB-231. Bar graph shows mean GP exposed on the outer leaflet (top of bar graph) and intracellular content (bottom of bar graph) in nmol per million cells (n = 3 biological replicates ± SD). c & f. Normalised proportion of top 12 lipid species in PC, PE, PI and PS classes found in the outer leaflet and intracellular content of MCF10A and MDA-MB-231. See *Lipidomics Explorer* for all species.

These analyses were restricted to GPs because PLA_2_ leaves SM and Chol intact in the outer leaflet, which were therefore not quantified in this study. Consequently, the transbilayer distributions of these lipid classes, and their potential contributions to plasma membrane asymmetry cannot be yet established.

## 4. Discussion

This study provides a quantitative lipidomic resource on a diverse panel of cancerous and non-cancerous cell models commonly used in preclinical research. We identified shared cancer-specific membrane features of lipid organisation and cell-surface properties.

A notable finding of this study was the common lipidomic signature across the melanoma cell lines. Melanoma is characterised by high intratumoral heterogeneity and cellular plasticity, which facilitates transitions between proliferative and invasive states, and allows adaptation to microenvironments and drug treatment ^27,28,38^. Despite this diversity, the melanoma cell lines examined here shared a similar whole-cell membrane lipid composition and a highly negative surface charge, distinguishing them from non-cancerous skin cells, including melanocytes. This shared membrane phenotype may represent a targetable vulnerability. Supporting this possibility, drug-naïve and drug-resistant melanoma cells retain similar membrane composition and biophysical properties and remain susceptible to melanoma-selective membrane-active peptides ^37,39^.

Plasma membrane lipid asymmetry is considered a fundamental feature of healthy mammalian cells, largely based on studies of RBCs ^14,36,40^, which have served as membrane models because they lack intracellular organelles. Consistent with previous reports, RBCs displayed an asymmetric distribution of GP classes, with PS and PE predominantly localised in the inner leaflet. However, the dominant lipid species within each GP class were similar between the inner and outer leaflets. In the other cancerous or non-cancerous cell lines examined, GP class and lipid species proportions in the outer leaflet were similar to those in the intracellular lipid pool. These findings suggest that the marked transbilayer asymmetry observed in RBCs is less evident in more complex nucleated cell models.

Despite the broad similarities, cancerous cells exhibited a more negative surface charge and have lower SM proportion than their non-cancerous counterparts. Reduced SM content may alter membrane organisation and increase membrane fluidity, properties associated with enhanced cancer cell proliferation, migration and metastasis ^41–43^. However, membrane biophysical properties depend on the collective organisation of lipids, proteins, glycans and other cell-surface components. Consistent with this complexity, surface charge did not always correspond to the proportion of outer-leaflet anionic phospholipids, indicating that additional membrane components and tumour-associated metabolic processes ^34,44,45^ contribute to the measured ζ-potential.

These membrane features have potential therapeutic relevance because differences in cancer cell membrane composition and biophysical properties may be exploited to achieve selective tumour cell targeting. For example, the affinity and selectivity of host-defence and anticancer peptides are strongly influenced by the physicochemical interactions with the membrane of the target cell ^46–48^. Similarly, lipid nanoparticle (LNP)-mediated delivery systems ^49^, such as in mRNA vaccines ^50^, rely on lipid-lipid interactions for successful cell-targeting, endosomal escape and efficient mRNA-protein translation. *Lipidomics Explorer* can support the design and interpretation of these approaches by providing quantitative lipid compositions and surface properties for commonly used cancer cell lines.

Several limitations should be considered. The panel contained a limited number of primary cell models because obtaining sufficient material for comprehensive lipidomic analyses is challenging due to their limited proliferative capacity and lifespan in culture. Immortalised non-cancerous cell lines were therefore included as relevant alternatives as they are commonly used as controls in drug screening and mechanistic studies. Our analysis was limited to lipid classes and sum-composition measurements and could not resolve some isobaric lipids within classes (e.g., odd-carbon numbered PCs from ether-linked PCs); fatty acyl composition or *sn*-regiochemistry; carbon-carbon double-bond position(s) or stereochemistry within fatty acyl chains or; quantify the Chol and SM on the outer leaflet. Higher mass-resolution and isomer-resolved lipidomics approaches ^51–53^, combined with broader panels of primary cells and tissues, will be required to define these features more comprehensively.

Overall, this study provides a foundational characterisation of lipid-class and fatty-acyl sum composition, outer-leaflet GP composition, and surface charge across commonly used cancerous and non-cancerous cell models. These data establish a translational resource for identifying cancer-associated lipid biomarkers and membrane features, and constructing more physiologically relevant experimental and computational membrane models. These models may improve predictions of membrane interactions, drug permeability, selectivity, and delivery, supporting the development of targeted therapeutics.

## 5. Funding sources

This research was funded by the Australian Research Council (ARC) Centre of Excellence for Innovations in Peptide and Protein Science (CE200100012), an ARC Future Fellowship (FT150100398), and by the Queensland University of Technology (QUT). S.T.H. was an ARC Future Fellow (FT150100398), S.J.B. is supported by an ARC Discovery Grant (DP190101486), L.P.C. is an ARC Future Fellow (FT230100724). The Translational Research Institute (TRI) is funded by a grant from the Australian Government.

## 6. Acknowledgements

Lipidomics and ζ-potential data were acquired at the Central Analytical Research Facility (CARF) at the Queensland University of Technology (Brisbane, Australia). The authors would like to thank Drs Berwyck Poad and Pawel Sadowski for their assistance at CARF. Routine mycoplasma testing was performed at the Translational Research Institute mycoplasma testing service, and cell authentication was verified at the QUT Genomics Research Centre Molecular Diagnostics Facility.

## 7. Author contributions

A.H.B., G.J.B.P., R.S.E.Y, S.J.B., S.T.H. contributed to the study design and conception. A.H.B., G.J.B.P., R.S.E.Y, S.J.B., S.T.H. developed methodology. A.H.B., G.J.B.P., R.S.E.Y, R.P., F.N.B, L.P.C., S.T.H did the experimental work, analyzed, and interpreted data. A.H.B., S.T.H. wrote the manuscript. All the authors read the manuscript and contributed specific expertise. S.T.H. and S.J.B. acquired funding and provided resources to conduct the experimental work of this study.

## Notes

https://benfield2026-lipidomics.netlify.app/#classes

### Competing Interest Statement

The authors have declared no competing interest.

